# A Genome-Wide Essentiality Map for T Cell Screening Quality Control and Target Prioritisation

**DOI:** 10.64898/2026.12.04.768813

**Authors:** Jennifer Hillis, Aris Aristodemou, Angelos Papadopoulos, Chara Mastrokalou, Daniel Barrell, Douglas Ross-Thriepland, Alex Kalinka, David Walter

**Affiliations:** Joint Astrazeneca-Cancer Research Horizons Functional Genomics Centre, Cambridge, UK; Cancer Research Horizons, Cancer Research UK, Cambridge, UK; Discovery Sciences, BioPharmaceuticals R&D, AstraZeneca, Cambridge, UK; Early Data Science, Translational Medicine, BioPharmaceuticals R&D, AstraZeneca, Cambridge, UK

**Keywords:** Genome-wide CRISPR screening, Primary human T cells, T cell essentiality, Genetic dependencies, Functional Genomics, Therapeutic target safety, CRISPR screening QC

## Abstract

Pooled CRISPR screening is a key tool for drug target discovery and functional genomics. While methods such as SLICE enable primary T cell screening, quality control relies on cancer-derived essentials because a well-defined non-malignant T-cell essentialome is lacking. To address this, we performed genome-wide CRISPR screens in healthy donor T cells to define a high-confidence set of T cell-essential genes. As a rare resource derived from healthy, non-malignant T-cells, this dataset provides a specific QC standard for future T-cell screening and serves as a valuable resource for early drug discovery, enabling de-prioritisation of targets associated with pan-T-cell toxicity.

## Background

T cells are central to immune-mediated control of cancer, yet the efficacy of current immunotherapies remains limited by tumour-induced immunosuppression and patient non-responsiveness. To expand the repertoire of therapeutic targets, a comprehensive understanding of the genetic programs regulating primary human T-cell survival is required.

CRISPR-Cas9 technology has revolutionized target discovery. Pooled CRISPR screening allows for the systematic, genome-wide evaluation of gene function by tracking gene ablation within a pooled cell population. However, executing these screens in primary human T cells has traditionally been bottlenecked by low viral transduction efficiencies and the limited ex vivo lifespan of non-immortalized immune cells (1, 2). To overcome these barriers the specialized hybrid platform SLICE (sgRNA Lentiviral Infection with Cas9 Electroporation) has been developed (3), combining lentiviral guide RNA delivery with Cas9 ribonucleoprotein electroporation to successfully enable genome-wide loss-of-function screening directly in primary T cells. Despite these technological advances, a critical gap remains: quality control metrics for primary T-cell screens still rely on essential gene sets derived from cancer cell lines. We propose that primary T cells possess an essentialome that differs from that seen across cancer models and that identification of a high-confidence T cell essential gene set will provide a better QC reference for T cell CRISPR screen validation and hit identification. Here, we apply the SLICE method with genome-wide screens in primary T cells from four healthy donors to define a high-confidence set of T cell essential genes. Essential genes identified included genes that are broadly essential across models, as well as T-cell specific genes linked to immune regulation and the altered metabolism seen in activated T cells (4-6). This resource derived from healthy, non-malignant T-cells, provides a specific QC standard for future T-cell screening and serves as a valuable resource for early drug discovery, enabling de-prioritisation of targets associated with pan-T-cell toxicity.

## Results and Discussion

To better define the set of essential genes in T cells, we performed genome-wide CRISPR-KO screening in stimulated healthy donor CD3+ T cells using the SLICE method (3) (Figure 1A, S1). Screens were conducted across two validated, well-performing genome-wide libraries (8): YusaV3 (7) (average of six guides per gene) and Vienna (8) (three guides per gene). All donor screens met standard pooled CRISPR quality control metrics (9), achieving greater than 150x transduction coverage, greater than 400x maintenance coverage, and greater than 70% Cas9 editing efficiency (Figure S1) . Two donors were screened per library, with samples taken at a variety of time-points (Figure 1A). Later time-points showed reduced readcounts for a subset of their respective libraries, consistent with dropout of essential genes and stochastic changes in guide frequencies over time (Figure 1B). Correlations between replicates also dropped past forty days (Figure 1C). Samples showed decreased library complexity over time (Figure 1D) as essential genes dropped out, with samples clustering by timepoint and then by donor (Figure 1E), demonstrating some donor variability. Log2 fold changes (log2FC) showed depletion of essential genes from the Achilles gene set compared to non-essential or other gene sets (Figure 1F), showing that generally cancer essential genes are also essential in T cells.

**Figure 1:**
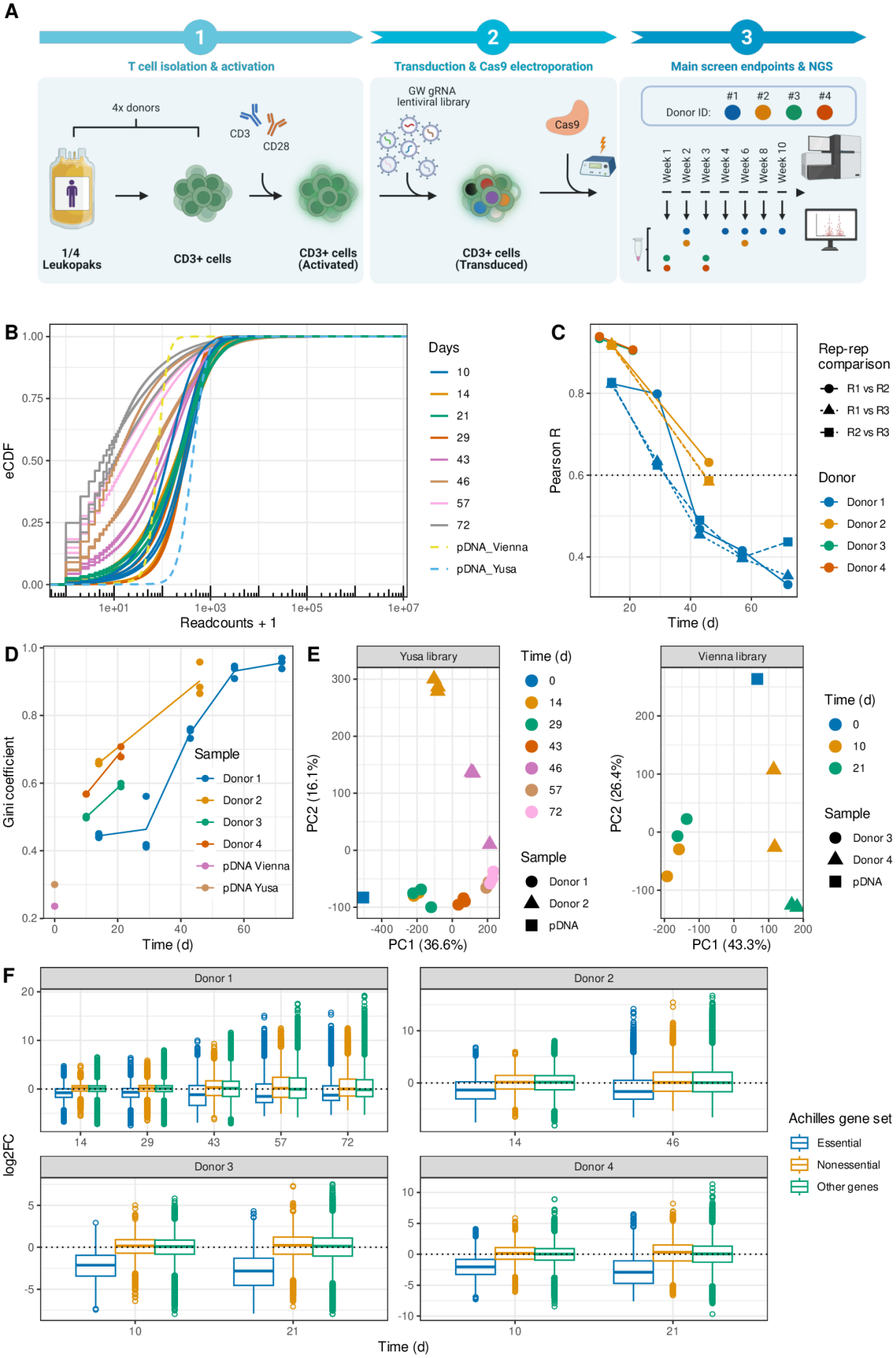
Quality control metrics for T cell CRISPR knockout screens performed suggest technical success. (A) Schematic of screen. (B) Empirical Cumulative Distribution Functions of sample read counts. (C) Pearson correlation R values of log_2_ fold changes (log_2_FC) against plasmid between technical sample replicates. log_2_FC calculated following median-ratio normalization of read counts. Dotted line represents arbitrary threshold for sample quality. (D) Changes in within-sample Gini coefficients over time. (E) Principal Component Analysis of scaled and centred read counts. (F) log_2_FC values against plasmid for Achilles (25Q2) essential and non-essential genes, accessed from DepMap (10).

Following the validation of screen technical performance, Chronos was used to analyse essentiality across the various time points used. To obtain an aggregate metric of probability of essentiality across donors, we used the individual probabilities of essentiality generated by Chronos to calculate the probability that a given gene is essential in at least three of the four donors tested (see methods for details). After multiple hypothesis testing correction, the set of genes with pFDR < 0.05 were deemed T cell essentials (Supplementary Table 1). The DepMap common inferred essential gene set showed strong essentiality in all donors, relative to genes not expressed in T cells used as negative controls (Figure 2A). T cell specific essentials (genes identified as essential excluding those in the DepMap common essentials set) covered the same gene effect range as all essentials identified in these screens (Figure 2A). Essentiality was generally correlated across donors and both libraries used (Figure 2B). Most DepMap common inferred essentials were called as T cell essentials by Chronos, with an additional large group of genes called as T cell essentials only (Figure 2C). These T cell-specific essentials overlapped strongly with genes that showed the highest difference in gene effect between T cells in this assay and non-T cell-derived DepMap lines (Figure S2). Within this T cell specific essentials gene set, ‘mitochondrial translation’ and ‘cellular respiration were significantly overrepresented gene ontology biological process terms (Figures 2D, S3), demonstrating T cells’ higher reliance on mitochondrial translation for proliferation and survival (4-6). Our data was then compared to data from Carnevale et. al. 2022 (11) who performed genome-wide CRISPR KO screening with the Brunello library on stimulated CD3+ cells, with sorting for dividing T cells. Under these conditions, they identified a much smaller set of genes required for proliferation, of which >40% were also identified in our data as T cell essentials with strong gene effects (Figure 2E). Genes identified in our study also included genes with lower gene effects not identified by Carnevale, perhaps due to their selection for dividing cells or shorter time-point used (Figure 2F). Despite the differing assay lengths and hit selection strategies between these studies, this represents a highly significant overlap and reinforces the robustness of our findings.

**Figure 2:**
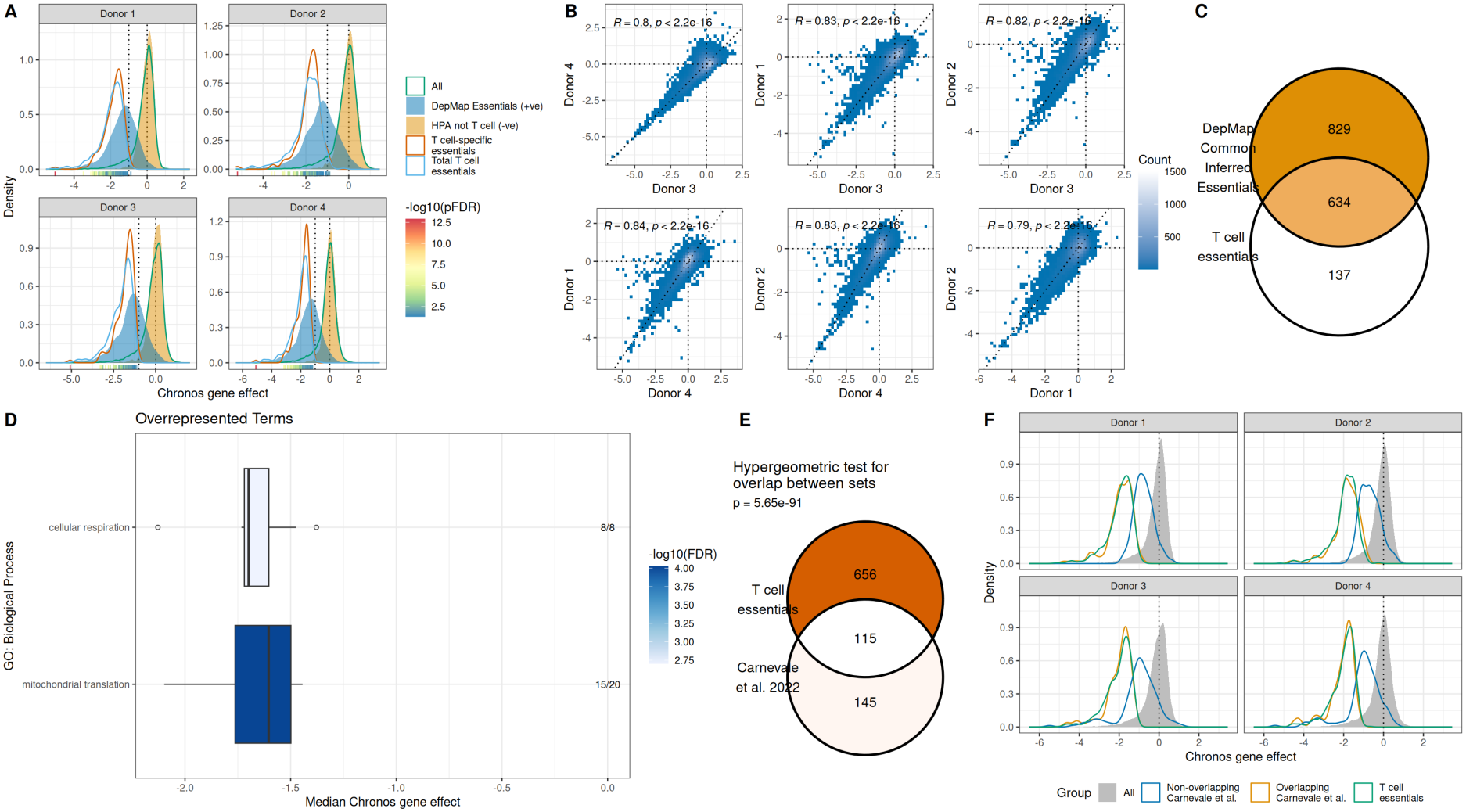
Identification of T cell-specific essential genes. (A) Chronos gene effect distributions for positive and negative control sets, genes called as essentials in T cell samples (pFDR < 0.05) and subset of T cell essentials not in DepMap common inferred essential set. Dashed lines highlight a gene effect of –1, defined as the median of all common essentials by DepMap, and 0, set as the median of nonessential controls by Chronos. (B) Correlation of Chronos gene effect values between donor samples used. R and p values from Pearson correlation test, not corrected for multiple testing. (C) Venn diagram showing overlap between genes called as essential in T cells (pFDR < 0.05) and the set of DepMap common inferred essentials (25Q2) detected in T cells. (D) Gene Ontology Biological Process terms significantly overrepresented (hypergeometric test, FDR-corrected p value < 0.05) within the set of T cell-specific essentials relative to the total set of essentials identified in T cells. Values next to boxplots represent fraction of genes corresponding to each term identified as a T cell-specific essential. (E) Venn diagram showing overlap between genes significantly depleted (MAGeCK neg.fdr < 0.05) in dividing stimulated mixed T cells (Carnevale et al., 2022) and T cell essentials. p value from hypergeometric test for overrepresentation of Carnevale et al. (2022) depleted set within set detected in this study. (F) Chronos gene effect distributions of T cell essentials (green) in addition to subsets overlapping (yellow) and not overlapping (blue) Carnevale et al. (2022) set.

## Conclusions

While pooled CRISPR screening in T-Cells is vital for uncovering therapeutic targets in immunology and immuno-oncology, the field has been constrained by a lack of cell-type-specific quality controls. Utilising the SLICE protocol and genome-wide CRISPR screening in healthy primary T cells, we have identified a high-confidence set of T cell essential genes.

Our results show that while there is significant overlap between common cancer and healthy T cell essential genes, relying solely on cancer-lineage dependencies risks compromising accurate hit calling by failing to account for non-malignant, context-specific biology, such as the increased metabolic reliance of stimulated T cells on mitochondrial translation (12). Our study focuses on pan-T cell essentiality to be applicable across T cell subtypes, though additional context-specific essential genes will be relevant within each subtype. Although our study utilises data from only 4 donors, the robust cross-donor and cross-library consistency observed here, alongside strong concordance with independent datasets, validates the fidelity of this resource.

We propose that use of this high-confidence T cell essential gene set for pooled T cell CRISPR screening QC will give better separation between essential and non-essential genes, reducing noise in the assay and increasing the window for hit finding. Use of this gene set as a QC standard will help to ensure the reproducible evaluation of future T cell screens. Ultimately, isolating the baseline healthy T cell essentialome empowers drug discovery teams to filter out pan-T-cells toxicities early, driving prioritisation of targets with a viable therapeutic window. In the future, we hope to see the publication of similar gene sets for other non-cancerous tissue types.

## Methods

### Cell sourcing and T cell isolation

Human peripheral blood cells were sourced from commercially purchased leukopaks (Bio-IVT #HUMANLMX50-0001128) obtained with appropriate donor consent and ethical approval. All samples were de-identified prior to receipt. T cells were isolated using the EasySep human T cell isolation kit (StemCell Technologies #17951) following the manufacturer’s protocol.

### Cell culture

As standard, T cells were cultured at 500,000-1,000,000 cells/ml in Immunocult-XF T cell expansion medium (StemCell Technologies #10981) supplemented with 5% heat inactivated human serum (Sigma #H3667), 1% Pen/Strep (Gibco #15140122) and 300IU Il-2 (Gibco #200-02). Cells were stimulated once a week with 20-25µl/ml Immunocult human CD3/CD28 T cell activator (StemCell Technologies #10991) and cultured horizontally in standard TC-treated flasks.

### Genome-wide libraries and lentivirus production

Two genome-wide CRISPR libraries were used in this study: the YusaV3 library, described in Ong et. al. and the Vienna single top3 library, the design and cloning of which is described in Lukasiak et. al. (8). Lentivirus for both libraries was produced as described in Lukasiak et. al. (8). To assess Cas9 editing efficiency, a fluorescent protein editing reporter was used. Lentivirus was produced from the pKLV2-U6gRNA5(gGFP)-PGKBFP2AGFP-W construct (Addgene #67980) using the same lentiviral production protocol. This reporter co-expresses BFP and GFP alongside a guide RNA targeting GFP, enabling quantification of Cas9 activity by measuring the loss of GFP fluorescence relative to constitutive BFP expression in transduced cells.

### Genome-wide library screen

T cells were isolated from 1/4 leukopak each from 4 donors, as above. 1 billion cells were seeded with CD3/CD28 activator overnight. Cells were transduced with respective libraries via spinfection to achieve a transduction rate <30% with at least 150x guide coverage. Spinfection was carried out at 1000g at 32°C for 45mins in 50ml tubes with a maximum of 15ml volume per tube and 1 µg/ml polybrene. Cells were reseeded for culture in the same virus-containing media used in spinfection and any additional polybrene needed for a final concentration of 1 µg/ml. After 3 days, transduction rate was assessed by flow cytometry and library-transduced cells were reseeded with 2 µg/ml puromycin. Selection was assessed after 4 days, and cells were reseeded with 2 µg/ml puromycin and CD3/CD28 activator. After another 4 days, selection was re-assessed and cells were frozen in CryoStor CS10 (StemCell Technologies #07930) at 1 million/ml. Cells were thawed and rested overnight before stimulation. In parallel 5 million non-transduced cells were spinfected, using the protocol described above, with 1ml BFP-GFP reporter virus. All cells were stimulated 3/4 days pre-electroporation. 5 days post-thaw of library-transduced cells, Cas9 electroporation was carried out on the Maxcyte ExPERT ATx using the Exp T cell 2 program and R-1000 processing assemblies (Maxcyte ER001M1-10) at 1 million cells/ml with 4 µM Cas9 protein (IDT #1081059). Reporter cells were electroporated in parallel using OC-100x2 processing assemblies (Maxcyte #SOC-1x2). Samples were rested at room temperature for 15min post-electroporation before seeding at 500,000/ml. Cells were expanded and stimulated 4 days post-electroporation. Baseline pellets were sampled a week post-electroporation. Reporter assay samples were assessed by flow cytometry at baseline timepoint. Cells were cultured at 500,000/ml per replicate sample with weekly stimulation. Endpoint pellets were sampled for NGS between days 10 and 72 post-baseline.

### Genomic DNA isolation, Next Generation Sequencing (NGS) library preparation and sequencing

Genomic DNA isolation and NGS library preparation were carried out as described in Lukasiak et. al., (8). Samples were pooled within each screen based on individual concentrations and sizes to achieve equimolarity in the pool. Pools were sequenced at approximately 200x coverage using either NovaSeq6000 or NovaSeqX instruments, at the core sequencing facility of the Cancer Research UK Cambridge Institute.

### Bioinformatic analysis

#### Quantification of sgRNA abundance

An AstraZeneca in-house exact-matching CRISPR counting algorithm (8) was used to process .fastq files and obtain sgRNA counts.

#### sgRNA count quality control

General quality control steps were performed on aligned read counts using custom R functions included in the .Rmd files provided as supplementary materials. Briefly, these include an examination of the coverage distribution for each sample and calculation of the Gini coefficient to visualise increasing inequality in read counts across the library over time.

Replicate-replicate Pearson correlations were performed using log_2_FC values against the relevant plasmid for each sample (13). Aligned read counts were first normalized for uneven sequencing depth using median-ratio normalization (14). log_2_FC values were then calculated between each sample’s normalized counts and those of its corresponding plasmid.

#### Dropout of control genes

Successful CRISPR editing was assessed by examining the log2FC distributions obtained above for sets of essential and non-essential genes (AchillesCommonEssentialControls and AchillesNonessentialControls, DepMap 25Q2 (10)), with depletion relative to the plasmid expected for the former, but not the latter, groups.

#### Essential gene identification

Identification of significantly depleted sgRNA was performed using Chronos v2.3 (Chronos bioRxiv, Chronos OG). A set of genes not detected in the T cell transcriptome ((15), Data available from v23.proteinatlas.org (16)) were used as negative controls. Samples were normalized to correct for uneven sequencing depth, and significant outliers were removed using the relevant Chronos functions (see vignette – https://github.com/broadinstitute/chronos/blob/master/Vignette.ipynb). The set of high-confidence essential genes common to multiple DepMap cell lines (CRISPRinferredcommonessentials, DepMap 24Q4 (17)) were used to generate a positive control gene effect distribution. The Chronos empirical Bayesian method (18) was then used to estimate probabilities of gene essentiality across the library for each donor.

The two libraries used were harmonized by converting gene names into their approved HGNC symbols where possible using HGNChelper (19). In cases where no mapping to a unique identifier was possible, original gene names were maintained. In cases where multiple genes mapped to the same unique identifier, the gene with the smallest standard deviation between donors, within each library, was maintained, with the rest being discarded.

#### (18)Calculation of combined probability of essentiality

To identify genes more likely to be essential across donors, we calculated a joint probability for each gene being essential in at least three out of the four donors tested, as follows:

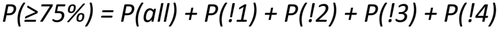

Where *P(all)* is the product of the probabilities of essentiality calculated by Chronos for each donor.

*P(!n)* is the product of the probabilities of essentiality for all donors except *n*, and 1 – *P(n)*.

After applying the above to all genes, we performed false discovery rate adjustment as described in Dempster et al (18): arranging the posterior probabilities in decreasing order, then taking one minus the cumulative mean. Genes with a false discovery rate-adjusted value under 0.05 were deemed essential in at least three out of four donors.

#### Gene Set Enrichment and Overrepresentation Analyses

GSEA of genes ranked by their median gene effect between the four donors were performed using functions in the fgsea R package (20). To test for enrichment of Gene Ontology terms amongst predefined gene groups, hypergeometric tests were performed using the phyper() function from the stats R package.

Gene Ontology terms, associated genes and their descriptions were obtained using the org.Hs.eg.db and GO.db R Bioconductor packages (21, 22).Where multiple pathways were examined, p-values were adjusted using the Benjamini-Hochberg method (23).

#### Deviation from median gene effect

A distance metric of the median gene effect of samples in this study from the median gene effect of non-T cell-derived lines in DepMap was calculated by subtracting the latter from the former.

#### Comparison to Carnevale et al. (2022)

Results for the stimulated mixed T cell CRISPRi screen condition from Carnevale et al. (11) were obtained from the publisher’s website. HGNChelper (19) was used to convert gene names into their HGNC symbols, where possible, before merger with Chronos results. Hits with neg.fdr < 0.05 were considered significantly depleted.

## Abbreviations

CRISPR: Clustered Regularly Interspaced Short Palindromic Repeats
SLICE: sgRNA Lentiviral Infection with Cas9 Electroporation

## Declarations

### Ethics statement

All human samples were obtained from commercial sources with appropriate donor consent and ethical approval. All samples were de-identified prior to receipt by the investigators. All in-house work with human samples or derivatives adhered to Ethics approval by North West – Haydock Research Ethics Committee statement reference 22/NW/0102.

### Consent for publication

Not applicable.

### Availability of data and materials

The datasets generated and analysed during the current study are available. Raw sequencing files and sgRNA counts have been deposited in ArrayExpress (E-MTAB-17640). The scripts, processed data and metadata used to run Chronos, analyse results and produce the figures in this publication are made available as constructible Docker images, located on Zenodo (code: 10.5281/zenodo.23981851; data: 10.5281/zenodo.23978252).

### Authors’ contributions

JH, DRT and DW conceived the project. JH and AP planned and performed the experiments. AA, CM and DB analysed the data. JH, AA, AP, AK and DW wrote the manuscript. DRT, AK and DW supervised the project. All authors reviewed and approved the manuscript.

## Acknowledgements

We are very grateful to our colleagues at Functional Genomics Centre for their contributions and useful advice. We also wish to thank Joshua Dempster for advice regarding the use of Chronos and feedback on the methods used to draw conclusions across donors.

## Author information

Jennifer Hillis and Aris Aristodemou contributed equally to this work.

