## Supplementary Figures for "A Genome-Wide Essentiality Map for T Cell Screening Quality Control and Target Prioritisation"

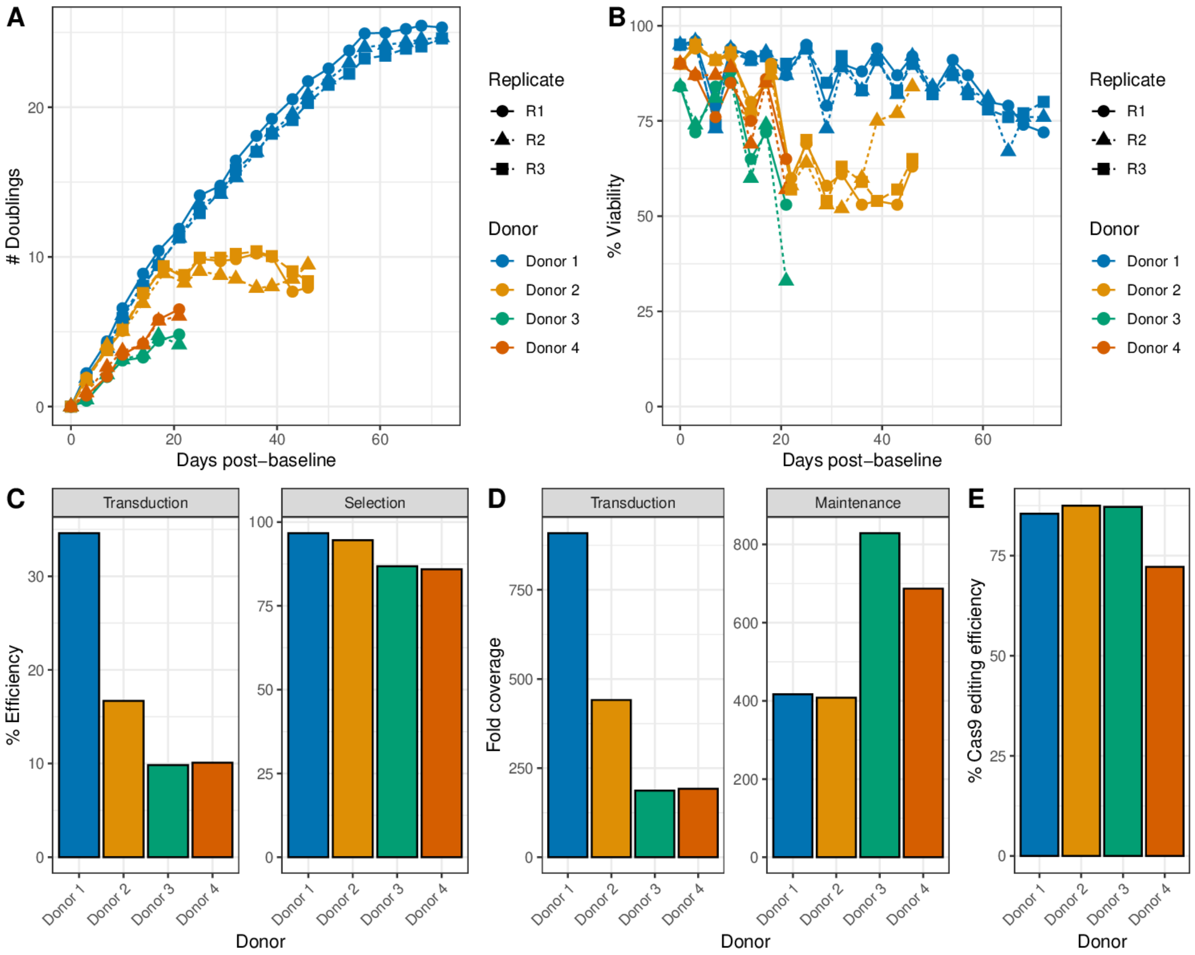


Supplementary figure 1: Cell growth and transduction metrics for primary T cell screens performed. (A) Number of doublings for each donor over experiment runtime. (B) Cell viability over experiment runtime assessed using AOPI staining. (C) Transduction and selection efficiencies of lentiviral/Cas9 transductions calculated using %BFP+ cells by flow cytometry. (D) Estimated fold coverage of transduced sgRNA libraries at point of transduction based on cell counts at point of transduction and over maintenance period preceding experiment start point. (E) Cas9 editing efficiency per donor calculated using transduced GFP reporter knockout.

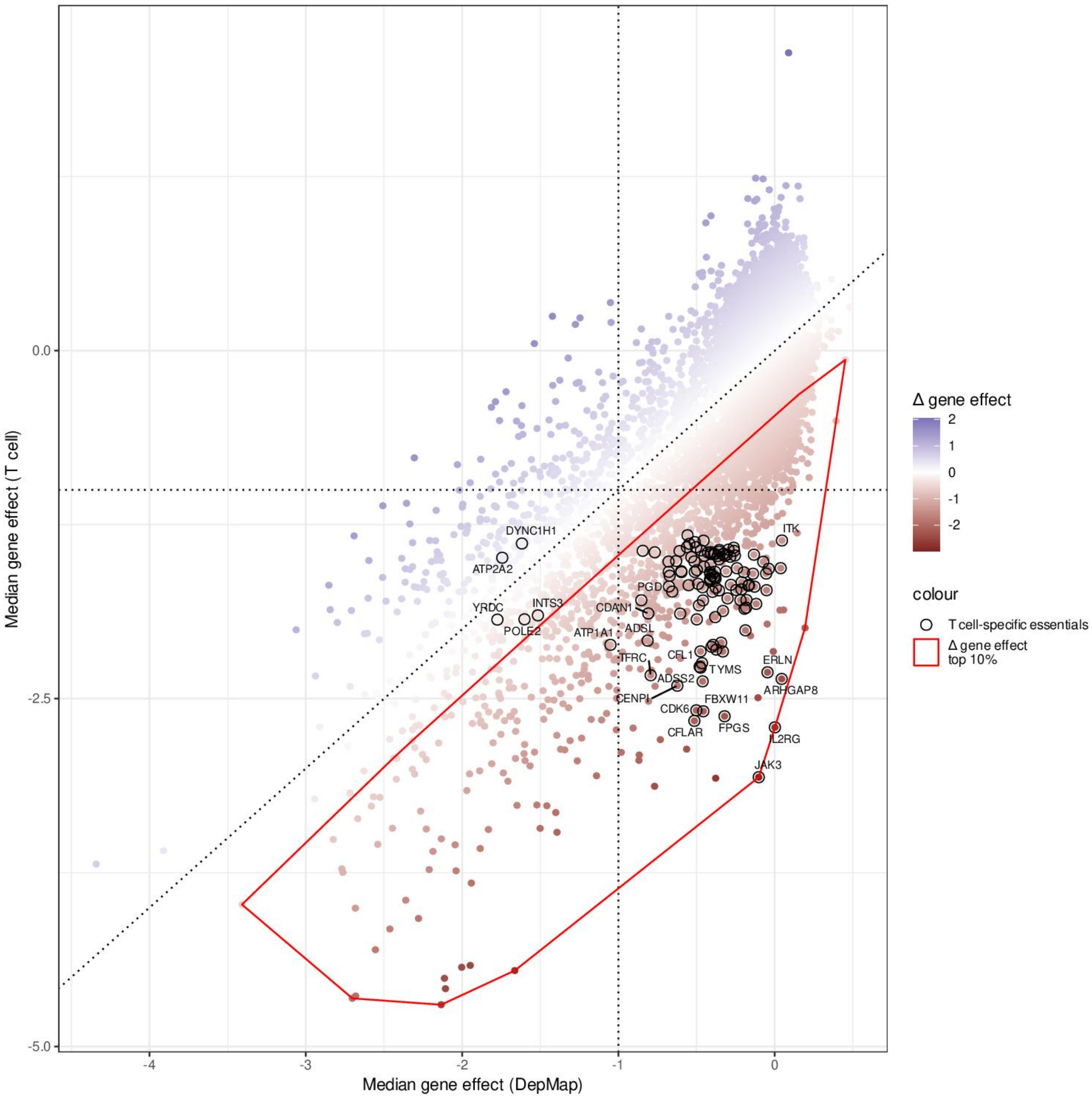


Supplementary figure 2: Genes designated T cell-specific essentials by our analysis fall largely within top 10% of genes with largest difference in median gene effect between the donors assayed and DepMap cell lines. All DepMap cell lines used to calculate medians, excluding those derived from T cells.

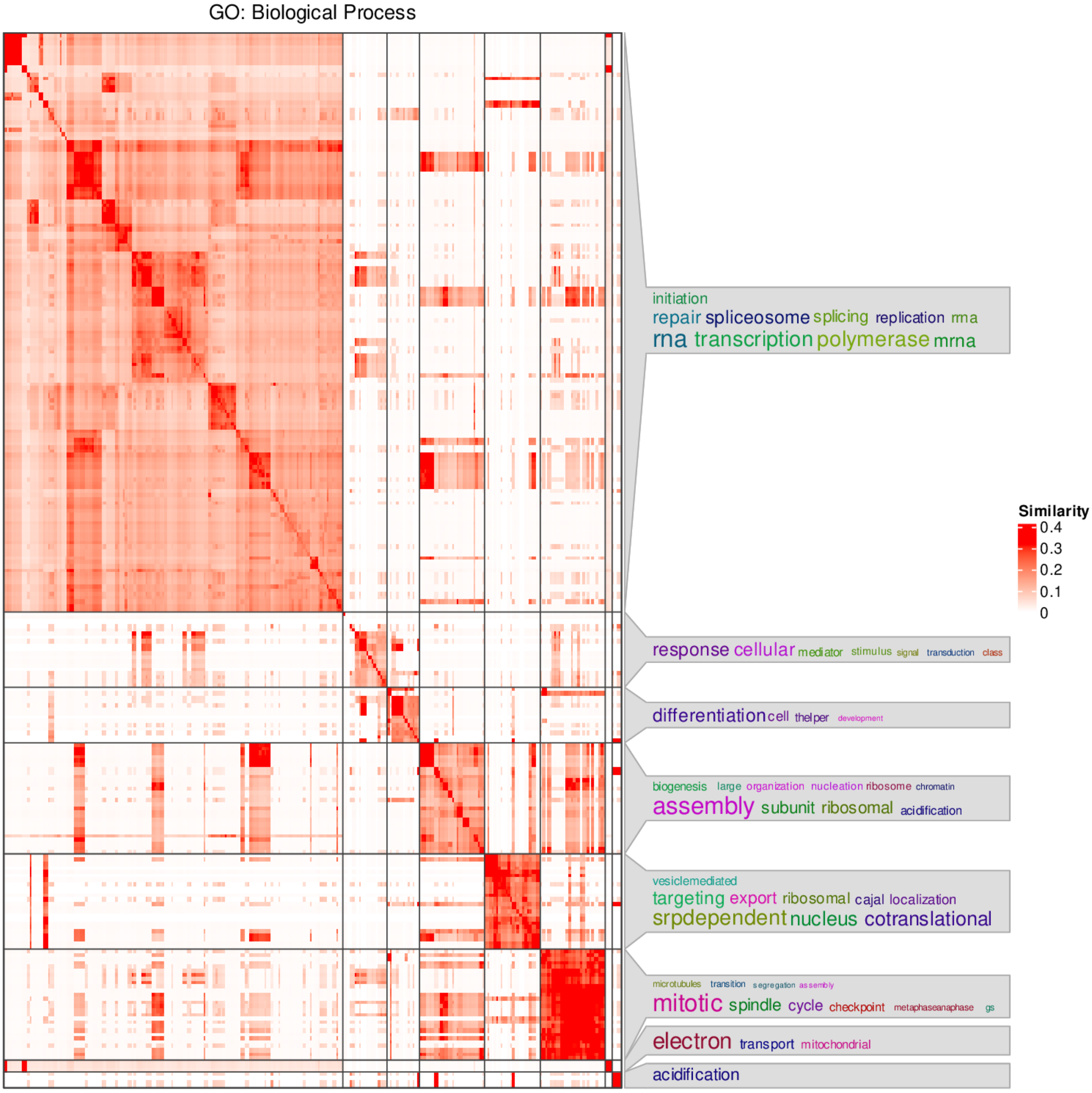

GO: Biological Process
initiation
repair spliceosome splicing replication rrna
rna transcription polymerase mrna
response cellular mediator stimulus signal transduction class
differentiation cell thelper development
biogenesis large organization nucleation ribosome chromatin
assembly subunit ribosomal acidification
vesiclemediated
targeting export ribosomal cajal localization
srpdependent nucleus cotranslational
microtubules transition segregation assembly
mitotic spindle cycle checkpoint metaphaseanaphase gs
electron transport mitochondrial
acidification
Similarity
0.4
0.3
0.2
0.1
0

GO: Cellular Compartment

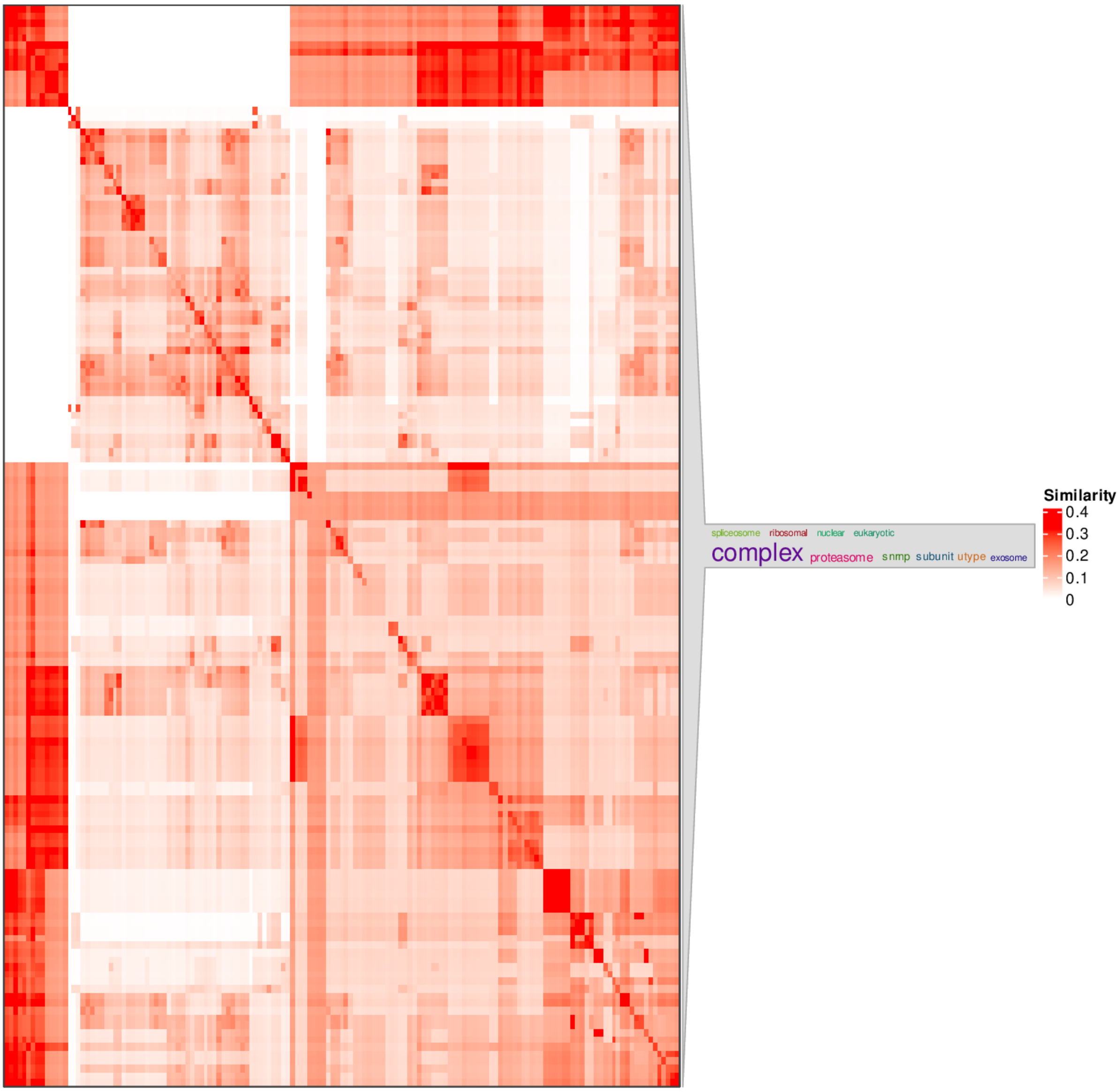

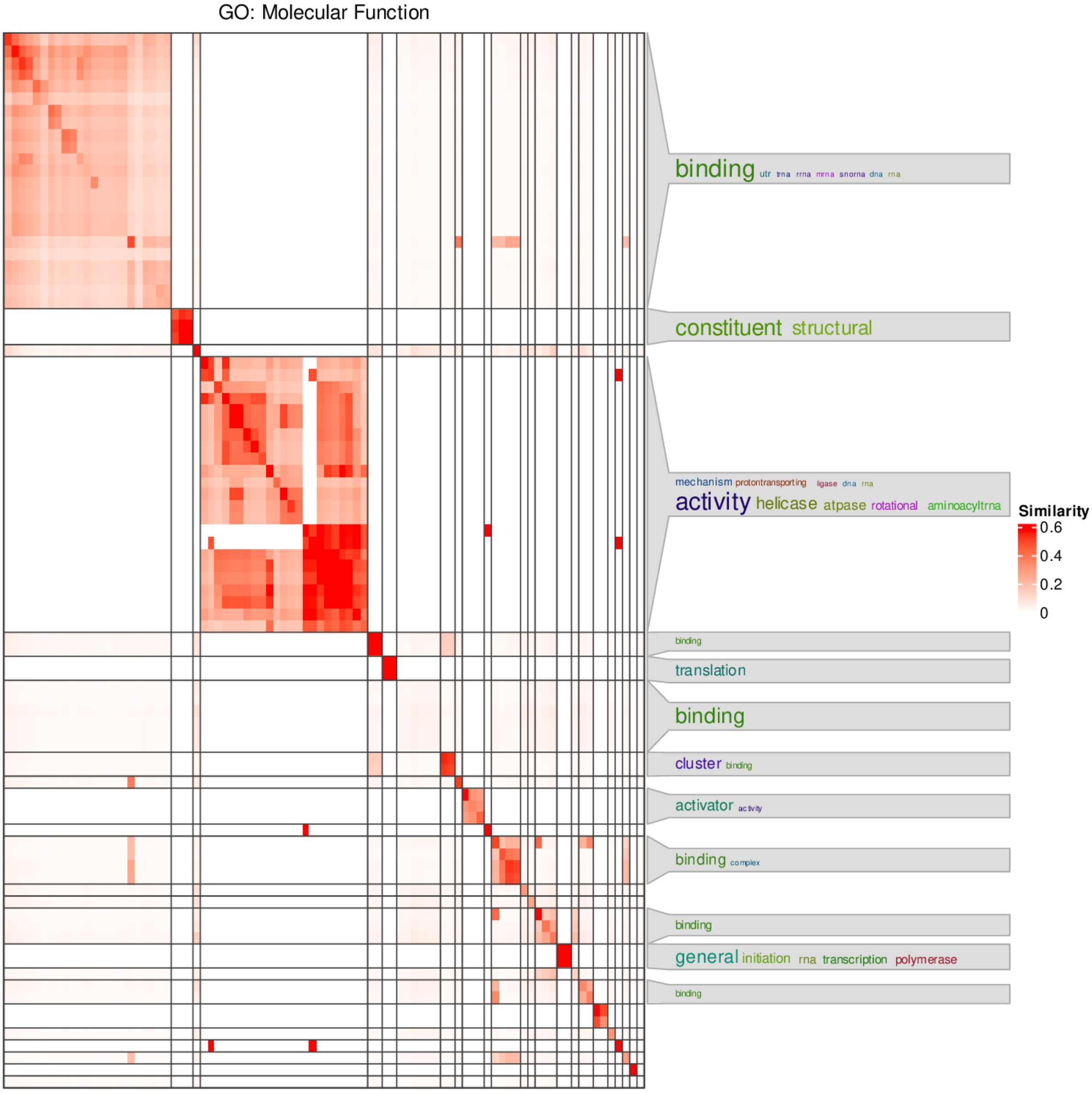


Supplementary figure 3: Clustering of significantly enriched (FDR < 0.05) Gene Ontology terms for all genes in library ranked by median gene effect. Generated using simplifyEnrichment (24).
